# Shared Slow-Wave State Coding with Distinct Traveling-Wave Reorganization Across Three Anesthetic Conditions in Non-human Primates

**DOI:** 10.64898/2026.12.08.772141

**Authors:** Hai Gu, Bin Zhang, Xiang Li, Longzhou Guan, Yang Zhou, Weiqi Zhu, Qian Xiang, Wuji Zhao, Xin Huang, Jing Guang, Bergman Hagai, Xiangyang Guo, Mingsha Zhang, Xiaoli Li, Yongzheng Han

## Abstract

**Background:** Different anesthetic agents can produce similar behavioral endpoints despite distinct molecular and circuit-level mechanisms. Whether electroencephalography (EEG) contains shared or distinct signatures across anesthetics remains unclear.

**Methods:** Multichannel EEG was recorded from two macaques during anesthesia sessions with propofol (n = 6), sevoflurane (n = 6), and esketamine administered on a background of sevoflurane anesthesia (n = 8). Behavioral arousal was scored from 0 to 4 using sequential responses to spontaneous movement, shaking/prodding, toe pinch, and corneal reflex. Spectral and traveling-wave analyses were performed. Traveling-wave dynamics were characterized along three dimensions: propagation extent, propagation order, and propagation pattern. Score- and drug-related effects were tested using linear mixed-effects models.

**Results:** Across anesthetic conditions, slow-wave power showed the most consistent association with behavioral arousal score, decreasing as arousal score increased (β = -0.110, 95% CI [-0.145 to -0.075], P < 0.001). Slow-wave power also increased with within-drug anesthetic concentration (β = 0.133, 95% CI [0.068 to 0.199], P < 0.001), and this concentration dependence was stronger in segments adjacent to arousal score transitions than in behaviorally stable segments (Δβ = 0.158, 95% CI [0.056 to 0.259], P = 0.003). In contrast, slow-wave traveling-wave dynamics showed drug-by-score interactions, most prominently for propagation extent and topology metrics. Propofol was associated mainly with reduced propagation extent and posteriorly biased organization, whereas esketamine-based condition was associated with changes in axial organization and anteriorly biased organization; no comparably stable state-coupled traveling-wave effects were identified under sevoflurane. These traveling-wave differences largely persisted after adjustment for matched slow-wave power.

**Conclusions:** Slow-wave power indexed a shared behavioral arousal state axis across three anesthetic conditions, whereas slow-wave traveling-wave organization revealed distinct cortical reconfiguration beyond power alone.

## Introduction

General anesthetics can produce a similar behavioral endpoint, suppression of arousal and responsiveness, despite differing molecular targets and circuit actions.^1–3^ Propofol is commonly associated with prominent slow and frontal alpha activity, whereas sevoflurane produces broadly similar slow-wave enhancement with its own characteristic spectral features.^4–6^ By contrast, the EEG effects of racemic ketamine appear to be dose dependent: during moderate sedation, ketamine may reduce certain sedative effects and increase high-frequency power, whereas at higher doses it can produce alternating slow-delta and gamma oscillations.^7–9^ These studies define characteristic EEG signatures for individual anesthetic agents. However, direct comparison across anesthetic drugs remains challenging because most previous studies have been conducted in different cohorts, under different experimental conditions, and often at different centers. As a result, it remains unclear which EEG features are shared across anesthetic drugs and which are drug specific. Addressing this question may be important for EEG monitoring in clinically relevant settings involving combined anesthesia.

Slow oscillations provide a logical starting point because they are among the most consistent electrophysiologic correlates of reduced arousal.^10–12^ However, spectral power alone may not fully capture cortical organization.^13^ A similar slow-wave power change across anesthetic agents does not necessarily imply identical network dynamics.^6^ Thus, we considered both oscillatory power and network organizational dynamics across different anesthetic conditions.

Oscillatory activity can form traveling waves, in which phase patterns propagate across the cortical surface rather than remain spatially stationary.^14–16^ Such dynamics have been linked to large-scale coordination and state-dependent cortical reorganization. In the slow range, traveling waves have been observed during sleep,^17^ and prior work has suggested that propofol anesthesia can modify cortical wave propagation.^18^ Yet most anesthesia studies still emphasize spectral power, coherence, or channel-averaged activity. These approaches are informative about the amount of oscillatory activity present, but they may obscure how that activity is organized across cortex.

Therefore, we examined multichannel EEG recordings from two macaques studied repeatedly under propofol, sevoflurane, and an esketamine-based anesthetic condition across graded behavioral arousal states. This repeated within-subject design provided a common experimental framework for assessing both shared and distinct features across anesthetic conditions. Firstly, we explored whether slow-wave power tracked arousal state consistently across agents, while comparing other frequency bands to assess the specificity of this relationship. And then, we quantified slow-wave traveling-wave dynamics using phase-gradient-based^19–21^ measures of propagation extent, order, and topology. This framework was designed to identify distinct spatiotemporal organization of cortical dynamics beyond slow-wave power changes shared across anesthetic drugs.

## Materials and Methods

### Ethical approval

All experimental procedures were approved by the Institutional Animal Care and Use Committee of Beijing Normal University (IACUC(BNU)-NKLCNL2021-16) and were conducted in accordance with the relevant guidelines, including the ARRIVE (Animal Research: Reporting of In Vivo Experiments) guidelines and the Guide for the Care and Use of Laboratory Animals published by the US National Institutes of Health.

### Animals

Adult macaques (Macaca mulatta; n = 2; [both male], [Macaque A:19yr; Macaque B:16yr], [Macaque A:9.8 to 10.7kg; Macaque B:14.9 to16.0kg]) were studied in this repeated-measures electrophysiologic investigation. These were survival experiments and all animals were returned to their home cages and monitored post–operatively, with no euthanasia at the end of the study.

### Study Design

A within-animal repeated-measures design was used. Each macaque underwent recordings within 3 anesthetic conditions—propofol, sevoflurane, and esketamine-based condition on a background of sevoflurane—with repeated experimental sessions (at least 2 sessions per condition per macaque). Six sessions were available for propofol, 6 for sevoflurane, and 8 for esketamine. For each condition, 16-channel EEG data were collected for 5 min at each predefined anesthetic concentration level. The concentration trajectory was arranged in a down-then-up sequence for propofol and sevoflurane, whereas esketamine was administered in an up-then-down sequence to avoid excessive excitation at high starting doses.

### Anesthetic Protocols

Atropine (0.02 mg·kg^-1^ intramuscularly) was administered 10 min before induction, followed by racemic ketamine (10 mg·kg^-1^ intramuscularly) for induction and transport. After transfer to the operating room, topical lidocaine was applied to facilitate endotracheal intubation, and then animals were mechanically ventilated by animal anesthesia system (Model 6125-100; Ugo Basile S.R.L Italy) (tidal volume: 8-10 mL·kg^-1^; respiration rate of 23–31/min, end-tidal CO_2_ of 40–42 mmHg, FiO_2_ = 1.0). Physiologic data, including heart rate, noninvasive blood pressure, oxygen saturation, respiratory rate, end-tidal carbon dioxide, end-tidal anesthetic gas concentration during sevoflurane sessions, and rectal temperature, was measured and recorded by a monitor (model K15A; Comen Medical Instruments Co., Ltd., Shenzhen, China).^22^ To minimize the influence of intramuscular racemic ketamine used during induction, EEG and related recordings began 80 min after ketamine injection.^2^ Venous access was established before maintenance anesthesia and data acquisition. Considering the potential for awareness under anesthesia and the fact that we assessed the depth of anesthesia based on the behavioral responses of macaques in the experiment, muscle relaxants were not administered throughout the entire experimental procedure.

Maintenance anesthesia was individualized according to behavioral assessment. Propofol was maintained using a target controlled infusion(TCI) system (HP TCI syringe pump, Medcaptain Medical Technology Co., Ltd., Shenzhen, China) based on the Paedfusor pharmacokinetic model,^23^ with concentration ranges adjusted according to the behavioral response of each animal(Macaque A:3.7-6.0μg/mL; Macaque B:4.2-6.5μg/mL). Sevoflurane was maintained at individualized end-tidal concentrations guided by behavioral assessment (Macaque A: 1.1-2.0 percent; Macaque B: 1.5-2.5 percent). In preliminary experiment, esketamine did not provide sufficient depth for stable head fixation alone; therefore, esketamine sessions were performed on a basic depth of sevoflurane anesthesia (Macaque A: 1.1 percent; Macaque B: 1.5 percent), with superimposed esketamine infusion titrated across sessions (from 0.5 mg·kg^-1^·h^-1^ to 3.5 mg·kg^-1^·h^-1^ , and then from 3.5 mg·kg^-1^·h^-1^ to 0.5 mg·kg^-1^·h^-1^)(The details refer to the supplementary material). In the current dataset, propofol and sevoflurane were treated as single-agent anesthetic conditions for analytic purposes, whereas the esketamine condition reflected this project-specific esketamine-based maintenance protocol.

A washout interval of at least 7 to 10 days was maintained between repeated trials in the same animal. Intravenous fluid support consisted of 5% glucose at 10 ml · kg^-1^ · h^-1^.

### Behavioral Assessment

Arousal state was assessed behaviorally using a macaque sedation scale adapted from prior nonhuman primate anesthesia studies and modified for the current project.^2, 24^ The behavioral examination proceeded in a fixed order: response to spontaneous movements, shaking/prodding, toe pinch, and corneal reflex. Across different levels of arousal, these responses were sequentially attenuated or lost. Based on this behavioral assessment, arousal state was assigned an ordinal arousal score ranging from 0 to 4.

### EEG Acquisition

EEG was recorded from 16 channels during each anesthetic session. Electrode positions were defined individually relative to cranial landmarks and adapted from the international 10-10 system. The selected channels included F3, F4, C3, C4, P3, P4, O1, O2, Fz, Cz, Pz, Oz, FC1, FC2, CP1, and CP2, referenced to the mastoids. Before electrode placement, the scalp was shaved and disinfected. EEG was recorded using single-use stainless-steel subdermal needle electrodes (NE-T-1500/19/0.4; Xi’an Fude Medical Electronics Co., Ltd., Xi’an, China; needle length, 19 mm; needle diameter, 0.4 mm; lead length, 1500 mm). The needle electrodes were inserted subdermally into the scalp to a depth of approximately 0.5-1.0 cm. Electrode-skin impedance was maintained below 5 k Ω. EEG signals were acquired using an EEG amplifier (Jiangxi Jielian Medical Equipment Co., Ltd., China; 1000 Hz sampling rate; DC-500 Hz bandwidth). For each predefined anesthetic concentration level, 5-min continuous EEG segments were collected for offline analysis.

### EEG Preprocessing and Spectral Analysis

Continuous EEG data were preprocessed offline in MATLAB using the EEGLAB toolbox.^25^ The data were first band-pass filtered between 0.5 and 40 Hz and down-sampled to 100 Hz. Independent component analysis was then performed to identify and remove components related to eye movements. After artifact correction, the signals were re-referenced to the common average reference before further analysis.

For each channel, time–frequency representations were computed using the *spectrogram* function in MATLAB. Each EEG segment was 5 min in duration, and time–frequency decomposition was performed using a 4s sliding window with a 0.5s step size over the 0.5–40 Hz range. Mean power was then calculated within the predefined total (0.5–40 Hz), slow (0.5–1 Hz), delta (1–4 Hz), theta (4–8 Hz), alpha (8–12 Hz), beta (12–30 Hz), and low gamma (30–40 Hz) bands by averaging all time–frequency bins within the target segment that fell within each frequency range. To validate the robustness of the time–frequency estimates, we additionally performed time–frequency analyses using the continuous wavelet transform (*cwt* in MATLAB) and the multitaper method (*mtspecgramc* in the Chronux toolbox)^26^, which yielded comparable results.

### Traveling wave analysis and metrics

For each preprocessed continuous EEG recording, a k-nearest-neighbor graph (k = 4) was constructed based on electrode spatial coordinates. Signals were band-pass filtered within the frequency band of interest using a zero-phase, non-causal FIR filter, and 10s were removed from both ends of the recording to reduce edge effects. Instantaneous phase was then extracted from the analytic signal obtained via the Hilbert transform. Local traveling-wave structure was estimated from the spatial phase field using a local phase-gradient model with distance weighting and a minimum-neighbor requirement of 4.^19–21^ Valid traveling-wave frames were identified by combining the model reliability mask with a fixed wave-strength threshold of 0.5. Sensitivity analyses were additionally performed using strength thresholds of 0.4, 0.6, and 0.7.

At the segment level, traveling-wave features were summarized using overlapping sliding windows. For different frequency bands, window length and step size were defined according to the corresponding center frequency, and traveling-wave metrics were computed within each window while segment coverage was recorded. We grouped the traveling-wave features into 3 conceptual dimensions: propagation extent, propagation order and propagation pattern. Propagation-extent metrics included Coverage, Strength_inMask and WeightedCoverage. Coverage was defined as the proportion of valid traveling-wave samples within a window, Strength_inMask as the mean wave strength within valid wave frames, and WeightedCoverage as the overall average jointly weighted by wave strength and validity. Propagation-order metrics included directional concentration (DirR1), axial concentration (DirR2) and normalized directional entropy (DirEntropyN). Propagation-pattern metrics included net propagation bias along the anterior–posterior and left–right axes (Vx and Vy), rotational magnitude (RotMag) and rotational asymmetry (RA). Vx and Vy were calculated as the strength-weighted averages of the cosine and sine of propagation angle, respectively, reflecting propagation along the anterior–posterior and left–right direction. RotMag and RA were derived by projecting channel-wise propagation vectors onto predefined anterior and posterior rotational templates, with RA defined as the normalized difference between the 2 rotational components. Because the three metrics of propagation extent were highly correlated, and WeightedCoverage was derived directly as a weighted combination of the other two metrics, we report only this metric in the main text as a proxy for propagation extent. The detailed calculation formula and explanation can be found in Table S2.

### Statistical Analysis

Statistical analyses were performed in MATLAB R2023a (MathWorks, Natick, MA, USA) using the Statistics and Machine Learning Toolbox (version 12.5). Absolute band-power measures were log10-transformed before modeling. The ordinal arousal score was mean-centered as cscore, and anesthetic concentration was standardized within each anesthetic condition as zconc. Unless otherwise specified, linear mixed-effects models included monkey and the relevant design factors as fixed effects and session as a random intercept. Models were estimated using restricted maximum likelihood, fixed-effect significance was evaluated with Satterthwaite’s approximation, and P values were adjusted within each family of tests using the Benjamini–Hochberg false discovery rate procedure. Post hoc simple slopes and prespecified contrasts were corrected in the same manner. ns, not significant; *P < 0.05; **P < 0.01; ***P < 0.001.

For spectral analyses, band power in each frequency band was modeled at the global level as log_band ∼ monkey + path + anesthetic-condition *cscore + (1|session) to test state dependence and anesthetic-condition-by-state interactions firstly. To evaluate whether the slow-wave effect varied by region, frontal and parietal slow-wave power were analyzed using log_slow ∼ monkey + path + anesthetic-condition *region*cscore + (1|session). Anesthetic-condition-specific simple slopes for cscore and prespecified slope contrasts were extracted from the fitted models.

To assess concentration dependence, band power was modeled as log_band ∼ monkey + path + anesthetic-condition *zconc + (1|session). For slow-wave power, we additionally tested whether the concentration–power slope differed between segments near behavioral arousal score transitions and behaviorally stable segments. Specifically, we fit log_slow ∼ monkey + path + anesthetic-condition + zconc*transition_status + (1|session), where segments adjacent to a score change within the same session were labeled transition-adjacent and all others were labeled stable.

For traveling-wave analyses, segment-level features with coverage fractions below 0.80 were excluded. Each feature was analyzed separately within each frequency band using feature ∼ monkey + anesthetic-condition *cscore + (1|session). Anesthetic-condition-specific simple slopes and pairwise slope contrasts were used to characterize anesthetic-specific arousal state coupling. To test whether these effects were independent of slow-wave power, matched global slow-wave power was added as a covariate: feature ∼ monkey + anesthetic-condition *cscore + log_slow + (1|session). Robustness was assessed by repeating traveling-wave analyses with mean- and median-based summaries.

## Results

The analytic dataset comprised EEG recordings from 2 macaques studied under 3 anesthetic conditions: propofol, sevoflurane and esketamine-based condition on a background of sevoflurane. In total, 20 recording sessions were available, including 6 propofol sessions, 6 sevoflurane sessions, and 8 esketamine-based sessions. Each session contained 7 to 19 concentration segments, with a total recorded duration of 2136 min. EEG was acquired continuously throughout each experiment. Because anesthetic concentration was adjusted gradually and monitored in real time, concentration labels were assigned only after the target level had stabilized, and each stabilized level was then maintained at least 5 min before proceeding to the next level. Accordingly, the 5-min EEG segments obtained after concentration stabilization were included in the statistical analyses, whereas EEG recorded during concentration transitions was used only for time–frequency characterization and was not entered into the statistical models. For traveling-wave analyses, segments with insufficient temporal coverage (coverage fraction < 0.80) were excluded to improve the stability and comparability of segment-level estimates. In total, 3 segments were excluded, and the remaining 238 segments were included in the final analyses.

### Slow-wave power changes with arousal score

We explored the EEG features which were shared across the 3 anesthetic conditions. Time–frequency representations from individual sessions showed that power changes in the slow band were most prominent and were most directionally consistent across propofol, sevoflurane, and esketamine-based condition (fig. 1). In linear mixed-effects models spanning all frequency bands, power in the slow, delta, theta, and alpha bands all decreased significantly as arousal score increased (slow: β = -0.110, 95% CI [-0.145 to -0.075], t = -6.111, P_FDR_ = 1.29 × 10^-8; delta: β = -0.076, P_FDR_ = 4.38 × 10^-7; theta: β = -0.073, P_FDR_ = 4.09 × 10^-9; alpha: β = -0.047, P_FDR_ = 6.72 × 10^-6). By contrast, other bands showed clearer anesthesia condition dependence, with significant anesthesia-condition-by-score interactions for beta (F(2, 222.55) = 9.67, P_FDR_ = 1.36 × 10^-4) and gamma (F(2, 219.80) = 9.77, P_FDR_ = 1.36 × 10^-4). Among all bands, the slow band showed a significant main effect of score (F(1, 226.61) = 37.34, P_FDR_ = 1.29 × 10^-8) but no significant drug-by-score interaction (F(2, 225.38) = 0.84, P_FDR_ = 0.434), making it the feature most consistent with a state marker across anesthetic conditions (fig. 2A, B).

**Figure 1.**
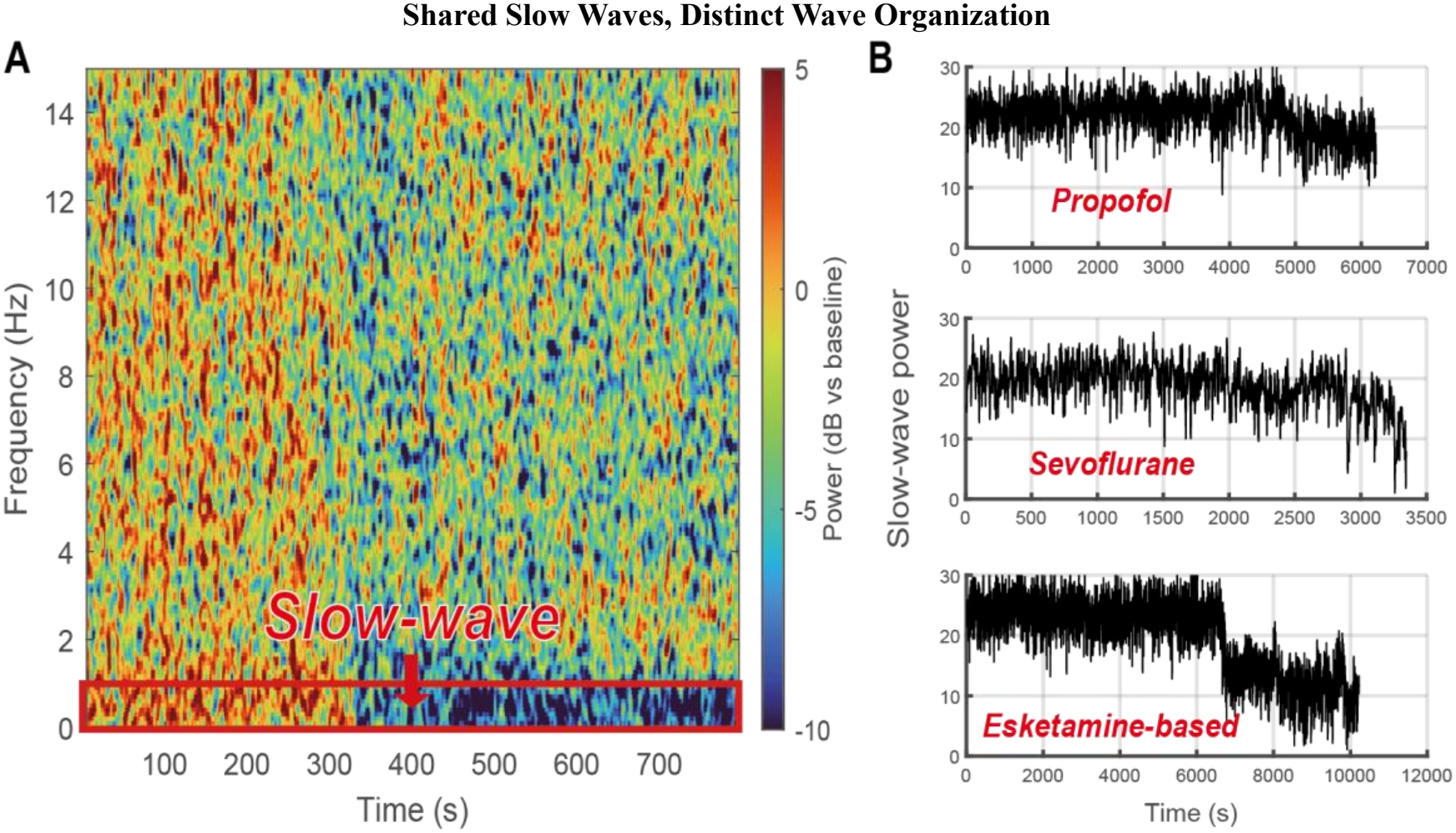
Representative time–frequency and slow-wave power profiles during anesthesia. (A) Example time–frequency spectrogram from a propofol experiment illustrating a segment with an evident behavioral arousal score change. The slow-wave band is outlined. (B) Representative slow-wave power trajectories across entire sessions for propofol, sevoflurane and esketamine-based condition, shown from top to bottom. The x-axis denotes time and the y-axis denotes slow-wave power.

**Figure 2.**
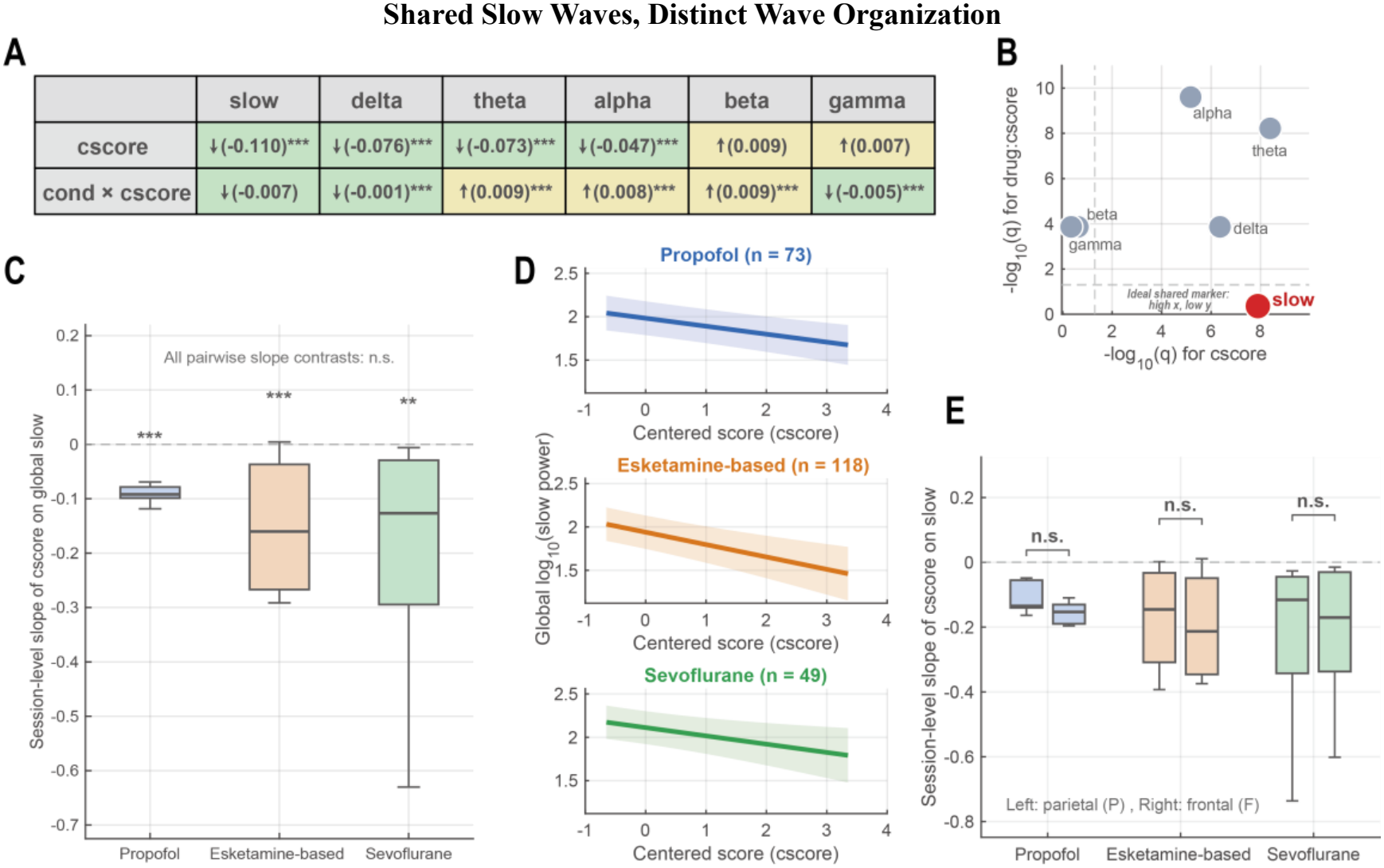
Slow-wave power analyses across anesthetic conditions. (A) Model-coefficient summary for centered arousal score (cscore) and the anesthesia-condition-by-cscore interaction (cond × cscore) across frequency bands. (B) Statistical summary for the cscore main effect and anesthesia-condition-by-cscore interaction across bands. (C) Anesthetic-condition-specific simple slopes for global slow-wave power versus cscore. (D) Fitted lines for global slow-wave power as a function of cscore in propofol, sevoflurane and esketamine-based condition; shaded areas indicate 95% CIs. (E) Region-stratified slope distributions for parietal and frontal slow-wave power in each anesthetic condition. Left and right boxplots denote parietal and frontal slopes, respectively. Center lines indicate medians, boxes interquartile ranges, and whiskers the data range. n.s., not significant.

Anesthetic-condition-specific simple-slope estimates further showed that slow-wave power was negatively associated with arousal score under all 3 anesthetics (propofol: β = -0.092, 95% CI [-0.135 to -0.048], t = -4.166, P_FDR_ = 6.58 × 10^-5; sevoflurane: β = -0.095, 95% CI [-0.166 to -0.024], t = -2.650, P_FDR_ = 0.0086; esketamine-based: β = -0.143, 95% CI [-0.209 to -0.076], t = -4.227, P_FDR_ = 6.58 × 10^-5). Pairwise comparisons of these slopes showed no significant between-condition differences (propofol vs. sevoflurane: Δβ = 0.004, 95% CI [-0.080 to 0.087], P_FDR_ = 0.934; propofol vs. esketamine-based: Δβ = 0.051, 95% CI [-0.029 to 0.130], P_FDR_ = 0.508; sevoflurane vs. esketamine-based: Δβ = 0.047, 95% CI [-0.050 to 0.145], P_FDR_ = 0.508), indicating that the relationship between slow-wave power and arousal score was well conserved across anesthetics (fig. 2C, D).

To test whether this result was region-specific, we repeated the analysis separately for frontal and parietal regions. Neither the region-by-score interaction (F(1, 450.34) = 0.03, P = 0.864) nor the anesthesia-condition-by-region-by-score interaction (F(2, 450.34) = 1.14, P = 0.321; fig. 2E) was significant, indicating that the association between slow-wave power and arousal score was broadly similar across frontal and parietal cortex. After stratification by anesthesia-condition and region, slow-wave power decreased significantly with increasing arousal score in every anesthesia-condition-by-region group(frontal: propofol β = -0.157, 95% CI [-0.200 to -0.113], P_FDR_ = 4.46 × 10^-11; sevoflurane β = -0.088, 95% CI [-0.161 to -0.015], P_FDR_ = 0.0178; esketamine-based β = -0.198, 95% CI [-0.263 to -0.133], P_FDR_ = 1.55 × 10^-8; parietal: propofol β = -0.123, 95% CI [-0.167 to -0.079], P_FDR_ = 1.08 × 10^-7; sevoflurane β = -0.141, 95% CI [-0.214 to -0.068], P_FDR_ = 1.87 × 10^-4; esketamine-based β = - 0.166, 95% CI [-0.231 to -0.100], P_FDR_ = 1.32 × 10^-6). In contrast, state-related changes in the other frequency bands were more anesthesia-condition dependent: esketamine-based condition showed a broad decrease below 12 Hz, whereas both propofol and sevoflurane showed reduced low-frequency power accompanied by increased high-frequency power, but with different transition points—around the theta band for propofol and the beta band for sevoflurane (Table S1).

### Slow-wave power increases with anesthetic concentration, with steeper changes during arousal score transitions

When anesthetic concentration was analyzed as a within-drug state variable, slow-wave power likewise increased with increasing anesthetic concentration (overall slope: β = 0.133, 95% CI [0.068 to 0.199], t = 4.010, P = 8.18 × 10^-5; fig. 3A, B). The drug-by-concentration interaction was not significant, or at most weak (F(2, 223.41) = 1.33, P = 0.266), indicating that the overall direction of the slow-wave–concentration relationship was broadly similar across anesthetics.

**Figure 3.**
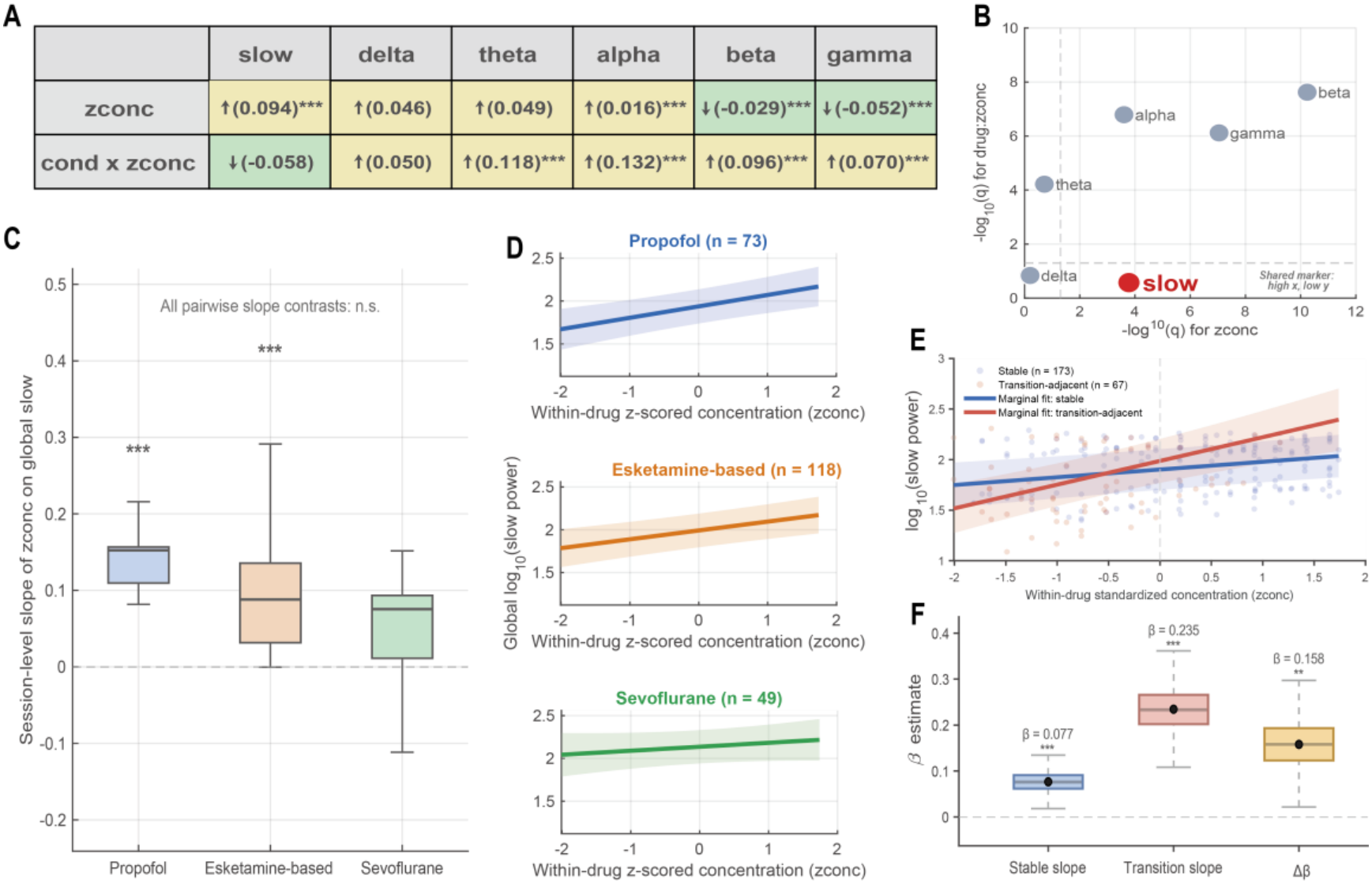
Slow-wave power analyses across within-drug anesthetic concentrations. (A) Model-coefficient summary for within-anesthesia-condition z-scored concentration (zconc) and the anesthesia-condition-by-zconc interaction (cond × zconc) across frequency bands. (B) Statistical summary for the zconc main effect and anesthesia-condition-by-zconc interaction across bands. (C) Anesthetic-condition-specific simple slopes for global slow-wave power versus zconc. (D) Fitted lines for global slow-wave power as a function of zconc in propofol, sevoflurane and esketamine-based condition; shaded areas indicate 95% CIs. (E) Fitted lines for global slow-wave power as a function of zconc in stable and transition-adjacent segments; shaded areas indicate 95% CIs. (F) Slope estimates for global slow-wave power versus zconc in stable segments, transition-adjacent segments, and all segments.

Anesthetic-condition-specific simple-slope analyses further showed that slow-wave power was positively associated with anesthetic concentration under propofol and esketamine-based condition (propofol: β = 0.133, 95% CI [0.068 to 0.199], P_FDR_ = 1.23 × 10^-4; esketamine-based: β = 0.103, 95% CI [0.054 to 0.153], P_FDR_ = 1.23 × 10^-4), whereas no significant effect was observed under sevoflurane (β = 0.046, 95% CI [-0.036 to 0.129], P_FDR_ = 0.268; fig. 3C, D).

We investigated whether the concentration dependence of slow-wave power differed between concentration intervals accompanied by a change in arousal score and those without such a change further (fig. 3E, F). In a model including transition status and its interaction with concentration, the concentration-by-transition interaction was significant (β = 0.158, 95% CI [0.056 to 0.260], t = 3.050, P = 0.0026), indicating that the relationship between slow-wave power and concentration was significantly modulated by arousal state transitions. Simple-slope analyses showed that in concentration intervals accompanied by score transitions, slow-wave power increased significantly with concentration, with a steeper slope (β = 0.235, 95% CI [0.141 to 0.328], P_FDR_ = 5.0 × 10^-6). In contrast, in intervals in which the arousal score remained unchanged, the association remained significant but was markedly weaker (β = 0.077, 95% CI [0.034 to 0.119], P_FDR_ = 6.74 × 10^-4). The difference between these 2 slopes was also significant (Δβ = 0.158, 95% CI [0.056 to 0.259], P_FDR_ = 0.0026). Together, these findings indicate that the sensitivity of slow-wave power to anesthetic concentration was concentrated primarily in dose ranges associated with arousal state transitions.

### Slow-wave traveling-wave dynamics change with arousal score in an anesthetic-condition-specific manner

Having established a consistent association between slow-wave power and arousal score, we examined whether the spatiotemporal organization of slow-wave activity also varied with arousal score next. Traveling-wave dynamics were evaluated along 3 dimensions: propagation extent, propagation order, and propagation pattern (fig. 4A, intuitive visualization results are shown in Figures S2 and S3). In the omnibus linear mixed-effects models, the dominant statistical signal arose from the anesthesia-condition-by-cscore interaction rather than from a uniform main effect of cscore, indicating that the manner in which slow-wave traveling-wave dynamics changed with arousal score was strongly anesthesia condition specific. These effects were most evident for metrics indexing propagation extent and propagation pattern (fig. 4B), with the clearest interactions observed for W-Coverage, Vx, Vy, and RA (W-Coverage: F(2, 217.76) = 12.16, P_FDR_ = 3.37 × 10^-5; Vx: F(2, 223.58) = 9.56, P_FDR_ = 2.49 × 10^-4; Vy: F(2, 216.83) = 4.64, P_FDR_ = 0.016; RA: F(2, 227.27) = 17.59, P_FDR_ = 9.50 × 10^-7). Within the propagation-order domain, the most prominent interaction was observed for DirR2 (F(2, 219.92) = 4.09, P_FDR_ = 0.025).

**Figure 4.**
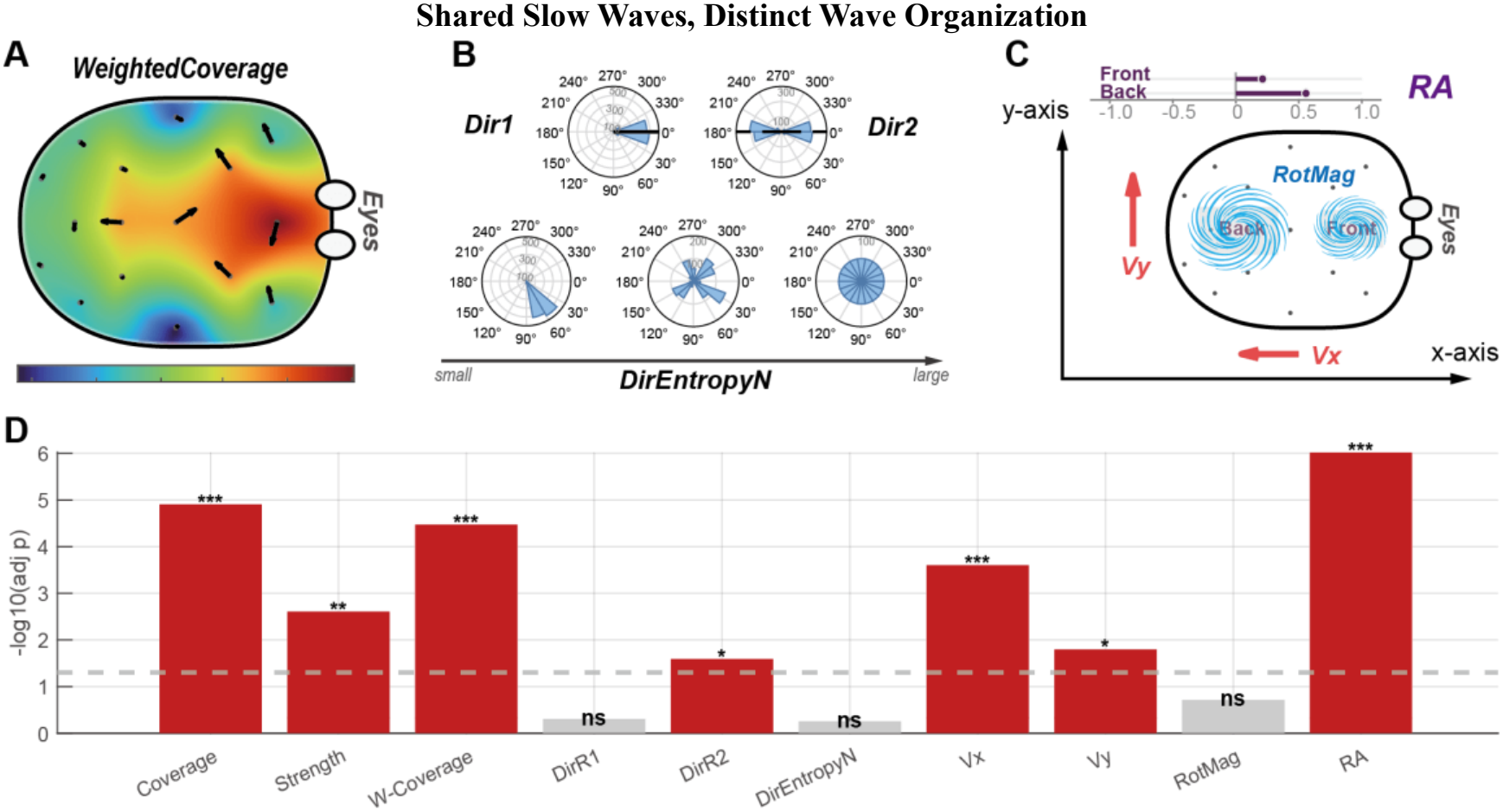
Traveling-wave feature framework and overview of anesthetic-condition-by-state interaction terms. (A) Schematic illustration of the propagation-extent dimension, using WeightedCoverage as an example. The scalp map depicts the spatial distribution of valid traveling-wave activity and local propagation vectors. (B) Schematic illustration of the propagation-order dimension. Example polar plots show directional concentration (Dir1), axial concentration (Dir2), and normalized directional entropy (DirEntropyN), from more concentrated to more dispersed directional distributions. (C) Schematic illustration of the propagation-pattern dimension. Vx and Vy denote net propagation bias along the x- and y-axes, respectively; RotMag denotes rotational magnitude; and RA denotes rotational asymmetry between anterior and posterior rotational components. (D) Overview of anesthetic-condition-by-cscore interaction terms from linear mixed-effects models for all traveling-wave metrics. Metrics are grouped by dimension, and bar height represents the corresponding significance level. The dashed horizontal line marks the nominal significance threshold.

Anesthetic-condition-specific simple-slope analyses further showed that the state-coupled traveling-wave features differed across anesthetic conditions (fig. 5). Under propofol, changes in arousal score were reflected mainly in propagation extent and propagation pattern, with significant effects for W-Coverage, Vx, Vy, and RA (W-Coverage: β = -0.018, 95% CI [-0.022 to - 0.013], t = -7.067, P_FDR_ = 5.60 × 10^-11; Vx: β = -0.002, 95% CI [-0.004 to -0.0005], t = -2.524, P_FDR_ = 0.018; Vy: β = -0.002, 95% CI [-0.003 to -0.001], t = -3.550, P_FDR_ = 0.001; RA: β = -0.116, 95% CI [-0.163 to -0.069], t = -4.843, P_FDR_ = 7.06 × 10^-6). Under esketamine-based condition, significant effects were concentrated instead in axial organization and propagation pattern, including DirR2, Vx, and RA (DirR2: β = -0.009, 95% CI [-0.015 to -0.003], t = -2.958, P_FDR_ = 0.010; Vx: β = 0.005, 95% CI [0.002 to 0.008], t = 3.556, P_FDR_ = 0.001; RA: β = 0.125, 95% CI [0.054 to 0.196], t = 3.460, P_FDR_ = 9.67 × 10^-4). By contrast, no stable state-coupled traveling-wave features were identified under sevoflurane condition.

**Figure 5.**
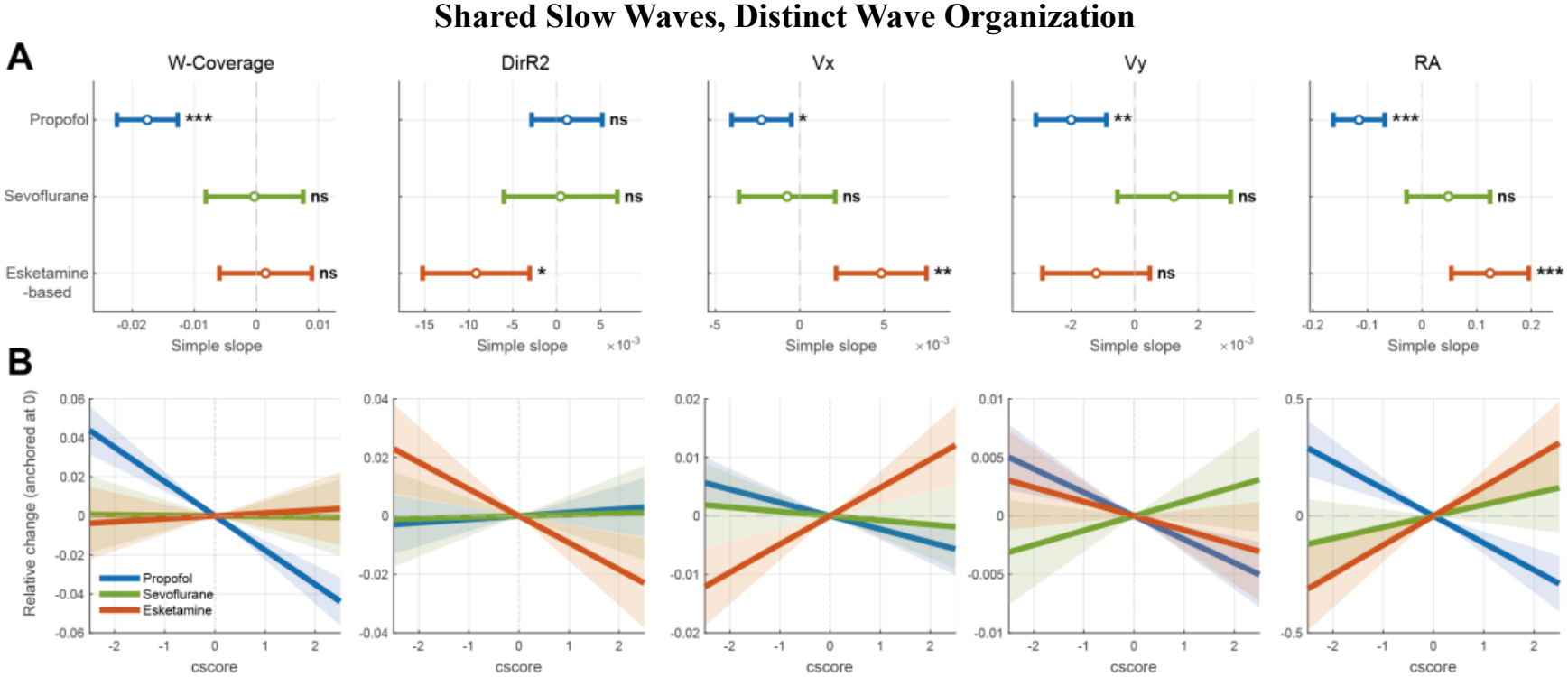
Anesthetic-condition-specific traveling-wave analyses across behavioral arousal state. (A) Anesthetic-condition-specific simple slopes for traveling-wave metrics versus centered awakening score (cscore). (B) Fitted lines for traveling-wave metrics as a function of cscore in propofol, sevoflurane, and esketamine-based condition; shaded areas indicate 95% CIs. From left to right, panels show W-Coverage, DirR2, Vx, Vy, and RA. In the top row, points indicate slope estimates and horizontal bars indicate 95% CIs.

Pairwise slope comparisons further demonstrated systematic differences between propofol and esketamine-based condition in how arousal score modulated slow-wave propagation bias and rotational topology (fig. 6). As cscore increased, propofol was characterized by stronger posteriorly biased propagation and a more posteriorly biased rotational preference, together with reduced global propagation participation. Consistent with this pattern, the slopes for Vx, RA, and W-Coverage all differed significantly between the 2 drugs (Vx: Δβ = -0.007, 95% CI [-0.010 to -0.004], P_FDR_ = 2.40 × 10^-4; RA: Δβ = - 0.240, 95% CI [-0.326 to -0.155], P_FDR_ = 1.38 × 10^-6; W-Coverage: Δβ = -0.019, 95% CI [-0.028 to -0.010], P_FDR_ = 2.78 × 10^-4). In contrast, esketamine-based condition showed the opposite pattern, with more anteriorly biased propagation and rotational preference, along with more pronounced changes in axial organization, most clearly reflected in the slope contrast for DirR2 (Δβ = 0.010, 95% CI [0.003 to 0.018], P_FDR_ = 0.015). These findings indicated that although both propofol and esketamine-based condition were associated with changes in behavioral arousal, the accompanying reorganization of slow-wave spatiotemporal structure differed substantially between them.

**Figure 6.**
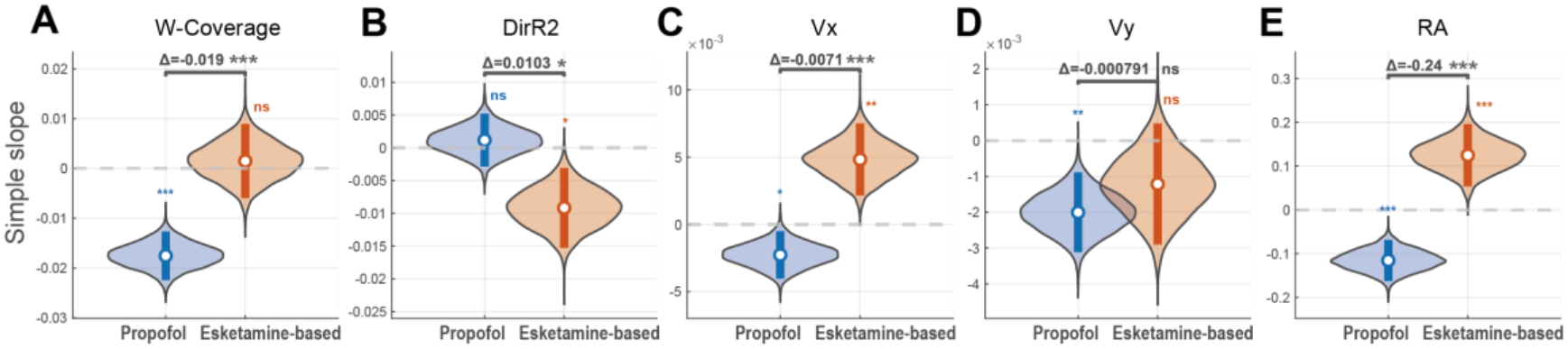
Pairwise contrasts of anesthetic-condition-specific traveling-wave slopes. Panels show pairwise comparisons of cscore slopes between propofol and esketamine-based condition for representative traveling-wave metrics. From (A) to (E), panels show W-Coverage, DirR2, Vx, Vy, and RA. Violin plots indicate the slope distributions for each anesthesia condition, with central points and vertical bars indicating summary estimates and 95% CIs. Brackets denote the between-anesthesia-condition slope contrast (Δ).

Among all slow-wave traveling-wave metrics, RA showed the largest effect size, with a standardized effect magnitude clearly exceeding that of the other measures (fig. S1). Overall, these findings indicate that although slow-wave power changed with arousal state across anesthetic conditions, the spatiotemporal organization of slow waves was reconfigured in a distinctly anesthetic-condition-specific manner. More intuitive visualizations of this reorganization are provided in figures S2 and S3.

### Traveling-wave drug specificity persisted after adjustment for slow-wave power

Because some traveling-wave features could, in principle, covary with slow-wave power itself, we explored whether the anesthetic-condition-specific traveling-wave effects would persist after controlling for matched segment-level global slow-wave power. After quality control and segment matching, 237 of 238 traveling-wave segments were retained for this secondary analysis.

In the adjusted models, the main findings were largely preserved. Among the prespecified traveling-wave metrics of interest, only median-based Vy and mean-based DirR2 were no longer significant after adjustment for matched slow-wave power (Vy_median: P_FDR_ = 0.051; DirR2_mean: P_FDR_ = 0.059). Otherwise, the anesthetic-condition-by-state interaction pattern remained essentially unchanged. In particular, the most robust adjusted effects were observed for rotational asymmetry (RA_mean: P_FDR_ = 2.0 × 10^-6; RA_median: P_FDR_ = 2.0 × 10^-6). and anterior–posterior propagation bias (Vx_mean: P_FDR_ = 5.24 × 10^-4; Vx_median: P_FDR_ = 2.11 × 10^-4), whereas the propagation-extent effect represented by WeightedCoverage also remained significant (WeightedCoverage_mean: P_FDR_ = 6.3 × 10^-5; WeightedCoverage_median: P_FDR_ = 6.6 × 10^-5). The adjusted simple-slope pattern was also consistent with the primary analysis. For example, mean-based RA remained strongly negative under propofol (β = -0.130, 95% CI [-0.178, -0.082], P_FDR_ = 7.58 × 10^-7), positive under esketamine-based condition (β = 0.100, 95% CI [0.027, 0.173], P_FDR_ = 0.0108), and not significant under sevoflurane. Likewise, mean-based Vx remained negative under propofol (β = -0.00262, 95% CI [-0.00445, -0.00080], P_FDR_ = 0.0075), positive under esketamine-based condition (β = 0.00426, 95% CI [0.00149, 0.00702], P_FDR_ = 0.0075), and not significant under sevoflurane, whereas WeightedCoverage remained significantly negative only under propofol (β = -0.0182, 95% CI [-0.0233, -0.0132], P_FDR_ = 5.47 × 10^-11). Overall, these results indicate that anesthetic-condition-specific slow-wave traveling-wave reorganization persisted after adjustment for matched slow-wave power and therefore was not fully explained by power differences alone.

## Discussion

The present study showed that slow-wave power and slow-wave traveling-wave organization provide different but complementary information about anesthetic brain state. Across propofol, sevoflurane, and esketamine-based conditions, slow-wave power showed the most consistent relationship with behavioral arousal level, supporting its role as a shared state axis across anesthetic conditions. By contrast, slow-wave traveling-wave dynamics exhibited marked anesthetic-condition-by-state interactions that remained evident after adjustment for matched slow-wave power, indicating that similar behavioral endpoints can be implemented through different spatiotemporal organizations of cortical activity. In other words, slow-wave power appeared to reflect a shared low-arousal state across anesthetic conditions, whereas the spatial organization of slow waves revealed anesthetic-condition-specific cortical reconfiguration.

Slow waves are a canonical electrophysiologic feature of multiple anesthetic agents. Lewis et al.^10^ found that under propofol condition, neuronal firing became increasingly restricted to narrow phase windows of the slow oscillation. They pointed out that enhanced slow-wave activity did not imply collective neuronal silence, but rather reflected a temporally and spatially fragmented pattern of neural activity. Notably, slow oscillations were found to emerge asynchronously across cortical regions.^10^ Torao-Angosto et al.^27^ similarly argued that, across sleep, light anesthesia, and deep anesthesia, slow oscillations exhibited “up-down-like” dynamics, and that deeper anesthesia corresponded to a less excitable regime rather than complete inactivity. Taken together, these findings^10, 27, 28^ suggested that anesthesia induced not only an enhancement of slow-wave power, but also a physiologically meaningful reorganization of spatiotemporal dynamics.

These dynamical features, particularly asynchrony, are naturally amenable to a traveling-wave perspective. Unlike traditional functional connectivity analyses, which emphasize relatively stable synchrony or fixed phase relationships, a traveling-wave framework captures continuously shifting phase offsets and propagating activity across cortex.^15, 29^ These phase-gradient-based traveling waves can further combine to form more complex spatiotemporal patterns. This is not merely a theoretical possibility. A recent study demonstrated that after propofol-induced loss of consciousness, propagating waves in the slow-delta range increase, become more organized, and show propagation directions distinct from those observed during wakefulness.^18^ These findings support the use of traveling-wave analysis to study anesthetic slow-wave dynamics.

Within traveling-wave framework, the three-dimensional dynamic metrics used here further characterize how slow waves are organized across cortex: whether broadly or locally, coherently or diffusely, along which dominant axis they propagate, and with what kind of rotational topology. Traveling waves may represent a spatiotemporal mechanism through which cortical resources and communication opportunities are redistributed under anesthesia. Sleep studies have shown that slow oscillations propagate across cortex as traveling waves, indicating that their spatial form is an explicit expression of underlying network architecture and coupling properties rather than noise.^17^ Therefore, slow waves during anesthesia should not be viewed solely as power changes, but as field-level dynamics with their own organizational principles.

This perspective also helps integrate prior studies of connectivity and information flow. Previous works have repeatedly shown that anesthetic-induced unconsciousness is associated with impaired frontoparietal feedback connectivity and reduced information flow.^6, 30–32^ Our findings are consistent with these literatures in identifying the anterior-posterior axis as a key organizational axis of anesthetic state transitions. At the same time, traveling-wave analysis provides additional information by showing how interregional relationships are organized across cortical space through phase structure. As arousal score increased, propofol was associated with a posterior shift in propagation bias and rotational topology, together with reduced propagation participation. This phenomenon is broadly consistent with prior observations of frontalized alpha organization^33^ during propofol-induced unconsciousness and with network analyses^34^ showing anterior displacement of hub structure during anesthesia followed by posterior reversion during recovery. By contrast, esketamine-based condition showed the opposite pattern: as arousal score increased, propagation and rotational topology became more anteriorly biased, and this anterior shift was driven by attenuation from frontal to parietal regions (Fig. S2). These findings are broadly compatible with prior reports that frontoparietal functional connectivity and information flow are altered during anesthesia.^31, 32^ However, unlike the proposal of Lee et al.^6^ that propofol, sevoflurane, and racemic ketamine all selectively disrupt frontal-to-parietal communication, our phase-gradient-based traveling-wave analysis suggests that propofol and esketamine-on-sevoflurane groups exhibit opposite frontal-parietal dynamical trajectories as arousal score changes. Our results suggest that, although both conditions are associated with shifts in behavioral arousal, their frontal-parietal reorganization proceeds along distinct dynamical trajectories.

In our dataset, slow-wave power under sevoflurane condition could still track arousal state, but we did not identify comparably stable traveling-wave features related to arousal. We do not interpret this as evidence that sevoflurane lacks structured traveling-wave dynamics. Rather, it may indicate that sevoflurane-related network reconfiguration is more strongly graded by drug concentration (Fig. S3) or that its slow-wave spatial organization is more heterogeneous and therefore less readily captured by the current traveling-wave metrics as stable state-coupled effects. Previous studies suggest that sevoflurane does not show the same stable, classic frontal synchronization/alpha anteriorization during loss of consciousness as propofol,^5^ but instead exhibits more distinctive network features.^4, 5^ This difference may relate to its multitarget mechanism of action.^35,36^

Overall, the present findings support the view that slow-wave power may generalize across anesthetic drugs because all three agents ultimately drive the system toward a low-arousal, low-integration state dominated by slow rhythms. By contrast, differences in propagation direction, coverage, axial organization, and rotational topology likely arise because the three anesthesia conditions alter cortical circuits in different ways. In this framework, they achieve similar behavioral endpoints through different spatiotemporal modes of organization.

This framework also has direct clinical implications. Combined anesthesia is common in clinical practice, and anesthetic EEG contains both state-related and drug-dependent components.^4, 6, 37, 38^ When anesthetic regimens combine agents whose EEG signatures overlap only partially, monitoring cannot assume that a single spectral feature carries the same state meaning across drug contexts. Common processed indices such as the bispectral index often perform well under more typical GABAergic anesthetic conditions, but may show bias or interpretive instability in ketamine-containing regimens.^39, 40^ Our findings suggest that state estimation across three anesthetic conditions and the identification of condition-specific cortical dynamics should be regarded as related but distinct monitoring tasks. A shared slow-wave power arousal axis, together with a distinct layer of anesthetic-condition-specific slow-wave spatiotemporal organization, may provide a more informative framework for EEG monitoring during combined anesthesia.

Several limitations should temper the interpretation of these findings. Most importantly, because esketamine alone could not produce a sufficient depth of anesthesia in macaques for the head fixing with ear bars, the esketamine-based condition was examined on a background of sevoflurane anesthesia. Although this design may better reflect the practical reality of combined anesthesia, it also complicates attribution of the observed effects. Importantly, however, the end-tidal sevoflurane concentration was held constant throughout the esketamine condition. Therefore, the observed changes in slow-wave power and traveling-wave organization under the esketamine-based condition can reasonably be related to esketamine administration, although we cannot determine whether these effects reflect esketamine itself or its combined interaction with sevoflurane.

Other limitations should also be considered. This was a repeated-measures primate study with dense within-animal sampling across sessions, which strengthened the estimation of within-condition state relationships; however, the number of animals was necessarily limited. Additionally, the 16-channel sensor-space analysis limited source-level inference, but it also kept the analytical framework close to a level of spatial sampling more compatible with clinical scalp electroencephalography than source-imaging approaches. Finally, arousal state was indexed using an ordinal arousal score, and concentration trajectories differed across anesthetic conditions. Together, these considerations primarily constrain mechanistic attribution, rather than undermining the central empirical dissociation observed here between shared slow-wave state coding across anesthetic conditions and condition-specific traveling-wave organization.

In conclusion, slow-wave power indexed a shared behavioral arousal state axis across the 3 anesthetic conditions, whereas slow-wave traveling-wave organization revealed drug-specific cortical reconfiguration beyond power alone. These findings support an EEG framework that separates shared state-related signals from drug-specific spatiotemporal organization. Such a framework might help guide monitoring strategies for combined anesthesia and across anesthetic conditions.

## Authors’ contributions

HG: Data curation; Formal analysis; Methodology; Writing - original draft; Writing - review & editing. BZ: Data curation; Formal analysis; Investigation; Methodology; Writing - original draft; Writing - review & editing. LX: Data curation; Investigation. LG: Resources; Software. YZ: Conceptualization; Data curation. WZ: Data curation. QX: Data curation. WZ: Investigation. XH: Resources; Software. JG: Project administration; Supervision. HB: Conceptualization; Methodology; Supervision. XG: Conceptualization; Supervision. MZ: Conceptualization; Funding acquisition; Project administration; Writing - original draft; Writing - review & editing. XL: Conceptualization; Funding acquisition; Project administration. YH: Conceptualization; Project administration; Supervision; Writing - original draft; Writing - review & editing.

## Declaration of Generative AI and AI-assisted technologies in the writing process

During the preparation of this work, the authors used OpenAI’s ChatGPT (version 5.4) only to improve readability and language. After using this tool, the authors reviewed and edited the content as needed and take full responsibility for the content of the publication.

## Supporting information

Supplemental Table S1,Table S2,Figure S1,Figure S2,Figure S3 and the Notes on the Pilot Study of Esketamine

## References

1. Hudetz AG, Mashour GA. Disconnecting consciousness: is there a common anesthetic end point? Anesthesia & Analgesia LWW; 2016; 123: 1228–40

2. Uhrig L, Sitt JD, Jacob A, et al. Resting-state dynamics as a cortical signature of anesthesia in monkeys. Anesthesiology 2018; 129: 942–58

3. Purdon PL, Sampson A, Pavone KJ, Brown EN. Clinical electroencephalography for anesthesiologists part I: background and basic signatures. Anesthesiology 2015; 123: 937

4. Akeju O, Westover MB, Pavone KJ, et al. Effects of Sevoflurane and Propofol on Frontal Electroencephalogram Power and Coherence. Anesthesiology 2014; 121: 990–8

5. Blain-Moraes S, Tarnal V, Vanini G, et al. Neurophysiological Correlates of Sevoflurane-induced Unconsciousness. Anesthesiology 2015; 122: 307–16

6. Lee U, Ku S, Noh G, Baek S, Choi B, Mashour GA. Disruption of frontal-parietal communication by ketamine, propofol, and sevoflurane. Anesthesiology 2013; 118: 1264

7. Akeju O, Song AH, Hamilos AE, et al. Electroencephalogram signatures of ketamine anesthesia-induced unconsciousness. Clinical neurophysiology Elsevier; 2016; 127: 2414–22

8. Guang J, Erdman HB, Nizri OB-Y, et al. Embracing Diversity: Sedative effects vary across drug chemistry and frequency domains. Neuropharmacology Elsevier; 2025; 278: 110580

9. Adam E, Kowalski M, Akeju O, et al. Ketamine can produce oscillatory dynamics by engaging mechanisms dependent on the kinetics of NMDA receptors. Proceedings of the National Academy of Sciences National Academy of Sciences; 2024; 121: e2402732121

10. Lewis LD, Weiner VS, Mukamel EA, et al. Rapid fragmentation of neuronal networks at the onset of propofol-induced unconsciousness. Proceedings of the National Academy of Sciences National Academy of Sciences; 2012; 109: E3377–86

11. Ní Mhuircheartaigh R, Warnaby C, Rogers R, Jbabdi S, Tracey I. Slow-wave activity saturation and thalamocortical isolation during propofol anesthesia in humans. Science translational medicine American Association for the Advancement of Science; 2013; 5: 208ra148-208ra148

12. Sleigh J, Pullon RM, Vlisides PE, Warnaby CE. Electroencephalographic slow wave dynamics and loss of behavioural responsiveness induced by ketamine in human volunteers. British Journal of Anaesthesia Elsevier; 2019; 123: 592–600

13. Bhattacharya S, Brincat SL, Lundqvist M, Miller EK. Traveling waves in the prefrontal cortex during working memory. *PLoS computational biology* Public Library of Science San Francisco, CA USA; 2022; 18: e1009827

14. Koller DP, Schirner M, Ritter P. Human connectome topology directs cortical traveling waves and shapes frequency gradients. Nature Communications Nature Publishing Group UK London; 2024; 15: 3570

15. Muller L, Chavane F, Reynolds J, Sejnowski TJ. Cortical travelling waves: mechanisms and computational principles. Nature Reviews Neuroscience Nature Publishing Group; 2018; 19: 255–68

16. Cruddas J, Pang JC, Fornito A. Cortical traveling waves in time and space: Physics, physiology, and psychology. Neuron Elsevier; 2026;

17. Massimini M, Huber R, Ferrarelli F, Hill S, Tononi G. The sleep slow oscillation as a traveling wave. Journal of Neuroscience Society for Neuroscience; 2004; 24: 6862–70

18. Bhattacharya S, Donoghue JA, Mahnke M, Brincat SL, Brown EN, Miller EK. Propofol Anesthesia Alters Cortical Traveling Waves. Journal of Cognitive Neuroscience 2022; 34: 1274–86

19. Alexander D, Trengove C, Wright J, Boord P, Gordon E. Measurement of phase gradients in the EEG. Journal of neuroscience methods Elsevier; 2006; 156: 111–28

20. Townsend RG, Gong P. Detection and analysis of spatiotemporal patterns in brain activity. *PLoS computational biology* Public Library of Science San Francisco, CA USA; 2018; 14: e1006643

21. Mohan UR, Zhang H, Ermentrout B, Jacobs J. The direction of theta and alpha travelling waves modulates human memory processing. Nature Human Behaviour Nature Publishing Group UK London; 2024; 8: 1124–35

22. Barttfeld P, Uhrig L, Sitt JD, Sigman M, Jarraya B, Dehaene S. Signature of consciousness in the dynamics of resting-state brain activity. Proceedings of the National Academy of Sciences National Academy of Sciences; 2015; 112: 887–92

23. Absalom A, Kenny G. ‘Paedfusor’pharmacokinetic data set. British journal of anaesthesia Oxford University Press; 2005; 95: 110–110

24. Uhrig L, Janssen D, Dehaene S, Jarraya B. Cerebral responses to local and global auditory novelty under general anesthesia. Neuroimage Elsevier; 2016; 141: 326–40

25. Delorme A, Makeig S. EEGLAB: an open source toolbox for analysis of single-trial EEG dynamics including independent component analysis. J Neurosci Methods 2004; 134: 9–21

26. Bokil H, Andrews P, Kulkarni JE, Mehta S, Mitra PP. Chronux: a platform for analyzing neural signals. Journal of neuroscience methods Elsevier; 2010; 192: 146–51

27. Torao-Angosto M, Manasanch A, Mattia M, Sanchez-Vives MV. Up and down states during slow oscillations in slow-wave sleep and different levels of anesthesia. Frontiers in systems neuroscience Frontiers Media SA; 2021; 15: 609645

28. Murphy M, Bruno M-A, Riedner BA, et al. Propofol anesthesia and sleep: a high-density EEG study. *Sleep* Oxford University Press; 2011; 34: 283–91

29. Uhlhaas P, Pipa G, Lima B, et al. Neural synchrony in cortical networks: history, concept and current status. Frontiers in integrative neuroscience Frontiers; 2009; 3: 543

30. Brown EN, Lydic R, Schiff ND. General anesthesia, sleep, and coma. New England Journal of Medicine Mass Medical Soc; 2010; 363: 2638–50

31. Pullon RM, Yan L, Sleigh JW, Warnaby CE. Granger Causality of the Electroencephalogram Reveals Abrupt Global Loss of Cortical Information Flow during Propofol-induced Loss of Responsiveness. Anesthesiology 2020; 133: 774–86

32. Troyas C, Ostertag J, Schneider G, García PS, Sleigh JW, Kreuzer M. Changes in intra-and cross-hemispheric directed functional connectivity in the electroencephalographic signals during propofol-induced loss of consciousness. Anesthesiology Wolters Kluwer; 2024; 142: 142–54

33. Purdon PL, Pierce ET, Mukamel EA, et al. Electroencephalogram signatures of loss and recovery of consciousness from propofol. Proceedings of the National Academy of Sciences National Academy of Sciences; 2013; 110: E1142–51

34. Lee H, Mashour GA, Noh G-J, Kim S, Lee U. Reconfiguration of network hub structure after propofol-induced unconsciousness. Anesthesiology 2013; 119: 10–1097

35. Lyu J, Cai H, Chen Y, Chen G. Brain areas modulation in consciousness during sevoflurane anesthesia. Frontiers in Integrative Neuroscience Frontiers Media SA; 2022; 16: 1031613

36. Franks NP. General anaesthesia: from molecular targets to neuronal pathways of sleep and arousal. Nature Reviews Neuroscience Nature Publishing Group UK London; 2008; 9: 370–86

37. Liang Z, Tang B, Chang Y, et al. State-related Electroencephalography Microstate Complexity during Propofol- and Esketamine-induced Unconsciousness. Anesthesiology 2024; 140: 935–49

38. Scheinin A, Kallionpää RE, Li D, et al. Differentiating drug-related and state-related effects of dexmedetomidine and propofol on the electroencephalogram. Anesthesiology Lippincott Williams & Wilkins; 2018; 129: 22–36

39. Faraoni D, Salengros J-C, Engelman E, Ickx B, Barvais L. Ketamine has no effect on bispectral index during stable propofol–remifentanil anaesthesia. British journal of anaesthesia Oxford University Press; 2009; 102: 336–9

40. Sengupta S, Ghosh S, Rudra A, Kumar P, Maitra G, Das T. Effect of ketamine on bispectral index during propofol--fentanyl anesthesia: a randomized controlled study. Middle East journal of anaesthesiology 2011; 21: 391–5

