## Supplemental Table S1,Table S2,Figure S1,Figure S2,Figure S3 and the Notes on the Pilot Study of Esketamine for "Shared Slow-Wave State Coding with Distinct Traveling-Wave Reorganization Across Three Anesthetic Conditions in Non-human Primates"

### Supplementary Material

**Notes on the Pilot Study of Esketamine**

In the pilot experiment, anesthesia was induced via intramuscular injection of ketamine (10 mg·kg^-1^) following the established protocol. Approximately 10 minutes later, the macaque was transferred to the operating room. After successful endotracheal intubation and establishment of intravenous access, a continuous infusion of esketamine was initiated at a rate of 1 mg·kg^-1^·h^-1^.

About 15 minutes after starting the infusion, we attempted to secure the macaque's head using ear bars as required by the experimental protocol. However, significant body movement occurred during the fixation attempt, preventing the procedure from being completed. The movements subsided after the manipulation was stopped.We then increased the esketamine infusion rate to 2 mg·kg^-1^·h^-1^. After a 15-minute equilibration period, a second attempt at head fixation was made, but the same issue with pronounced movement recurred, and the attempt was aborted. Subsequently, the esketamine dose was escalated to 4 mg·kg^-1^·h^-1^. Following another 15-minute period, the attempt again failed due to vigorous movement. Finally, the dose was increased to 6 mg·kg^-1^·h^-1^. Even after an extended wait, head fixation using the ear bars remained unachievable.

Ultimately, head fixation was accomplished under sevoflurane (2%) anesthesia. Following fixation, an esketamine infusion was started at 3 mg·kg^-1^·h^-1^, and the sevoflurane concentration was gradually decreased in 0.1-0.2% increments. When the sevoflurane concentration reached 0.6%, significant body movement reemerged, necessitating an increase in sevoflurane to re-establish an adequate anesthetic depth.

Two separate pilot experiments were conducted, both yielding similar outcomes. The esketamine infusion rates tested already exceeded the recommended dosage range provided in the drug literature. Therefore, we concluded that esketamine monotherapy, within the tested dose range, was insufficient to provide the anesthetic depth required for head fixation with ear bars in this model. Consequently, a combined anesthetic regimen of esketamine and low-dose sevoflurane was adopted for the main study to ensure adequate and stable anesthesia.

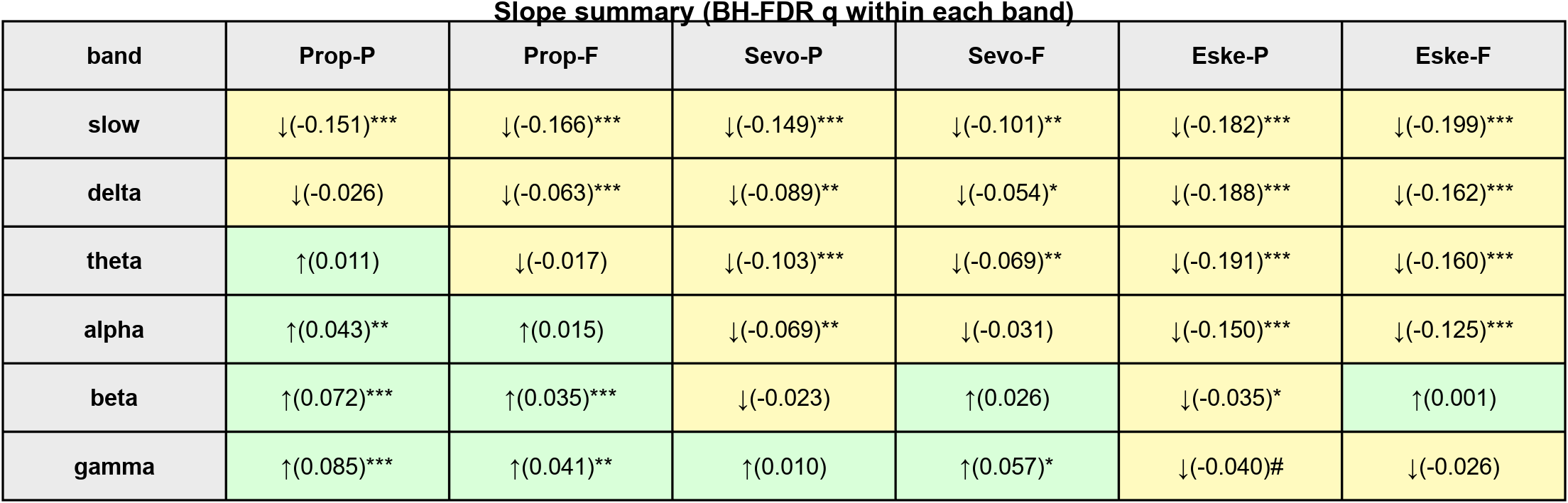

**Table S1. Region-specific simple slopes of spectral power versus behavioural arousal score across frequency bands.**

Values show condition- and region-specific simple slopes from linear mixed-effects models testing the association between behavioural arousal score and log-transformed band power. Columns indicate anesthetic condition and cortical region: Prop, propofol; Sevo, sevoflurane; Eske, esketamine-based condition; P, parietal region; F, frontal region. Arrows indicate the direction of the slope, with ↑ indicating a positive association and ↓ indicating a negative association. Values in parentheses are slope estimates. Statistical significance was corrected within each frequency band using the Benjamini Hochberg false discovery rate procedure. #q<0.10; *q<0.05; **q<0.01; ***q<0.001. Cell shading indicates slope direction, with yellow denoting negative slopes and green denoting positive slopes.

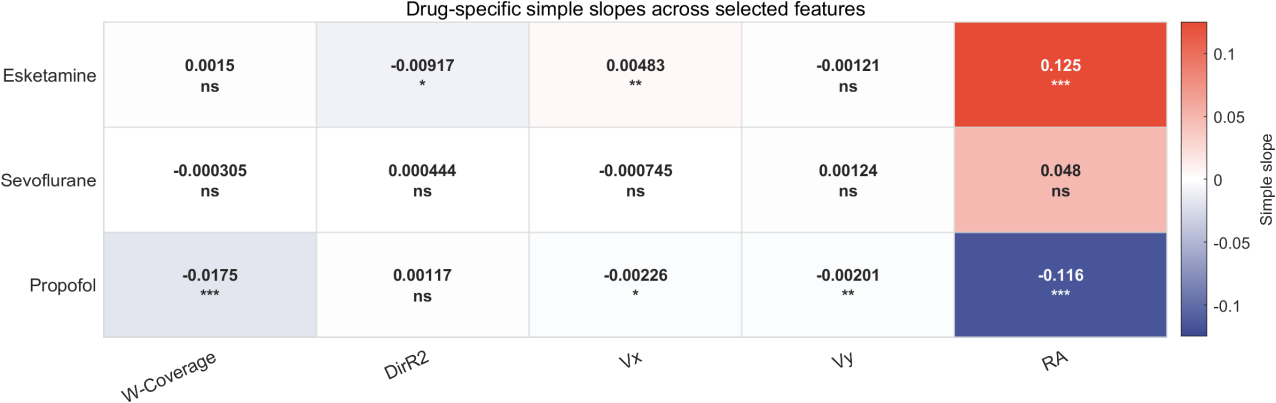

**Figure S1. Condition-specific simple slopes of selected slow-wave travelling-wave features.**

**Heatmap showing condition-specific simple slopes for the association between behavioural arousal score and selected slow-wave travelling-wave features. Rows indicate anesthetic conditions, and columns indicate representative travelling-wave metrics, including weighted coverage (W-Coverage), axial directional concentration (DirR2), anterior–posterior propagation bias (Vx), left–right propagation bias (Vy), and rotational asymmetry (RA). Values in each cell denote the estimated simple slope for behavioural arousal score. Colour indicates slope direction and magnitude, with red representing positive slopes and blue representing negative slopes. Statistical significance is indicated within each cell: ns, not significant; *P<0.05; **P<0.01; ***P<0.001.**

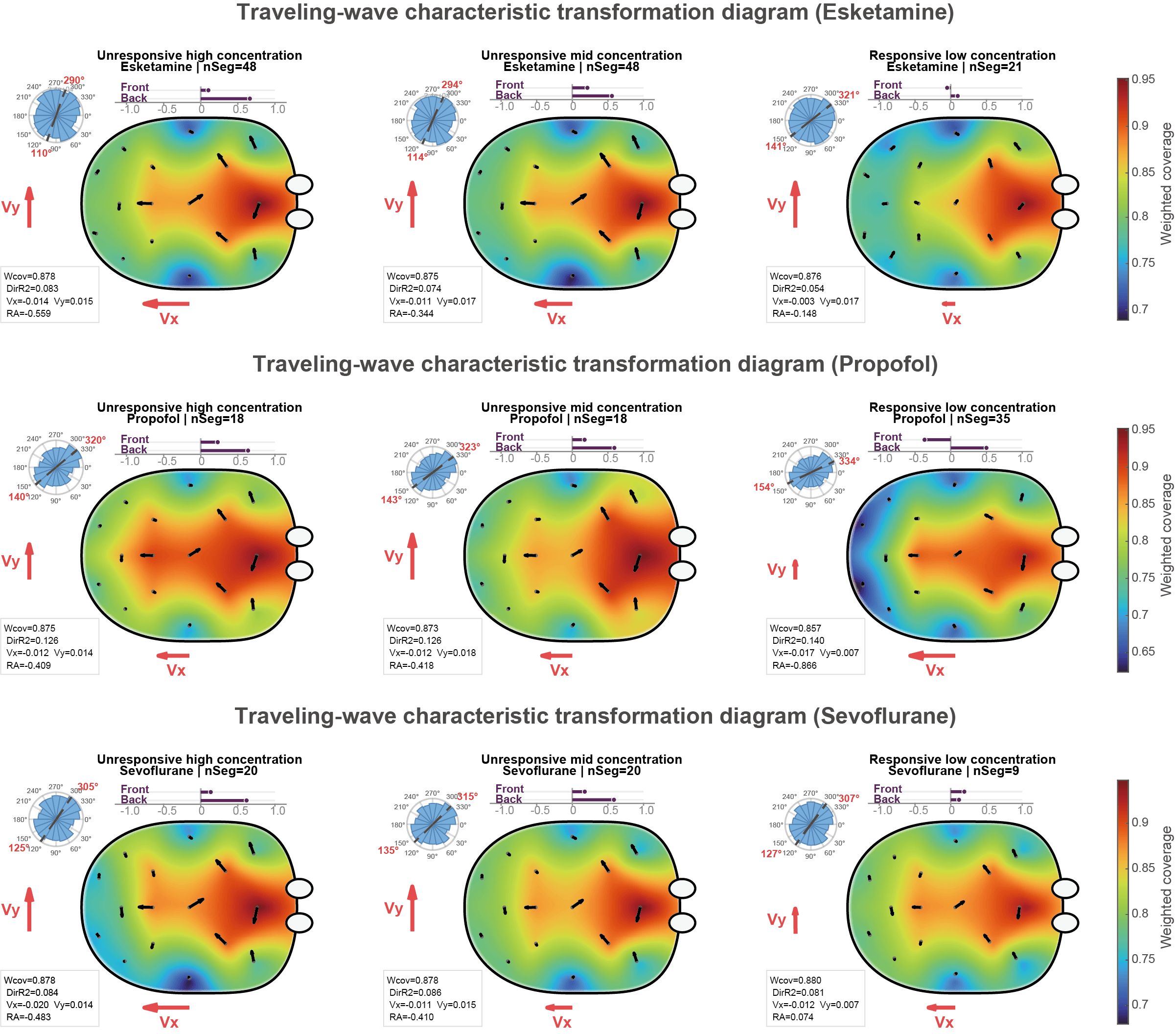

**Figure S2. Representative slow-wave travelling-wave transformations across response/concentration groups under three anesthetic conditions.**
Representative slow-wave travelling-wave patterns are shown for the esketamine-based condition, propofol, and sevoflurane. Each row represents one anesthetic condition, and each column represents one response/concentration group. For each condition, segments with the arousal score >0 (preserved behavioural responses) were pooled as the responsive low concentration group, whereas unresponsive segments were divided by concentration into middle and high concentration groups.

In each panel, the scalp map shows slow-wave travelling-wave activity. Colour indicates weighted coverage, and black vectors indicate local propagation direction estimated from the spatial phase-gradient field. Red coordinate arrows indicate anterior–posterior propagation bias (Vx) and left–right propagation bias (Vy), with arrow length representing bias magnitude. The rose plot summarizes propagation-direction distribution; the black dashed line and red angle denote the DirR2 axial direction and axial angle. The upper bar plot shows anterior- and posterior-centred rotational template-matching strengths, from which rotational asymmetry (RA) was calculated.

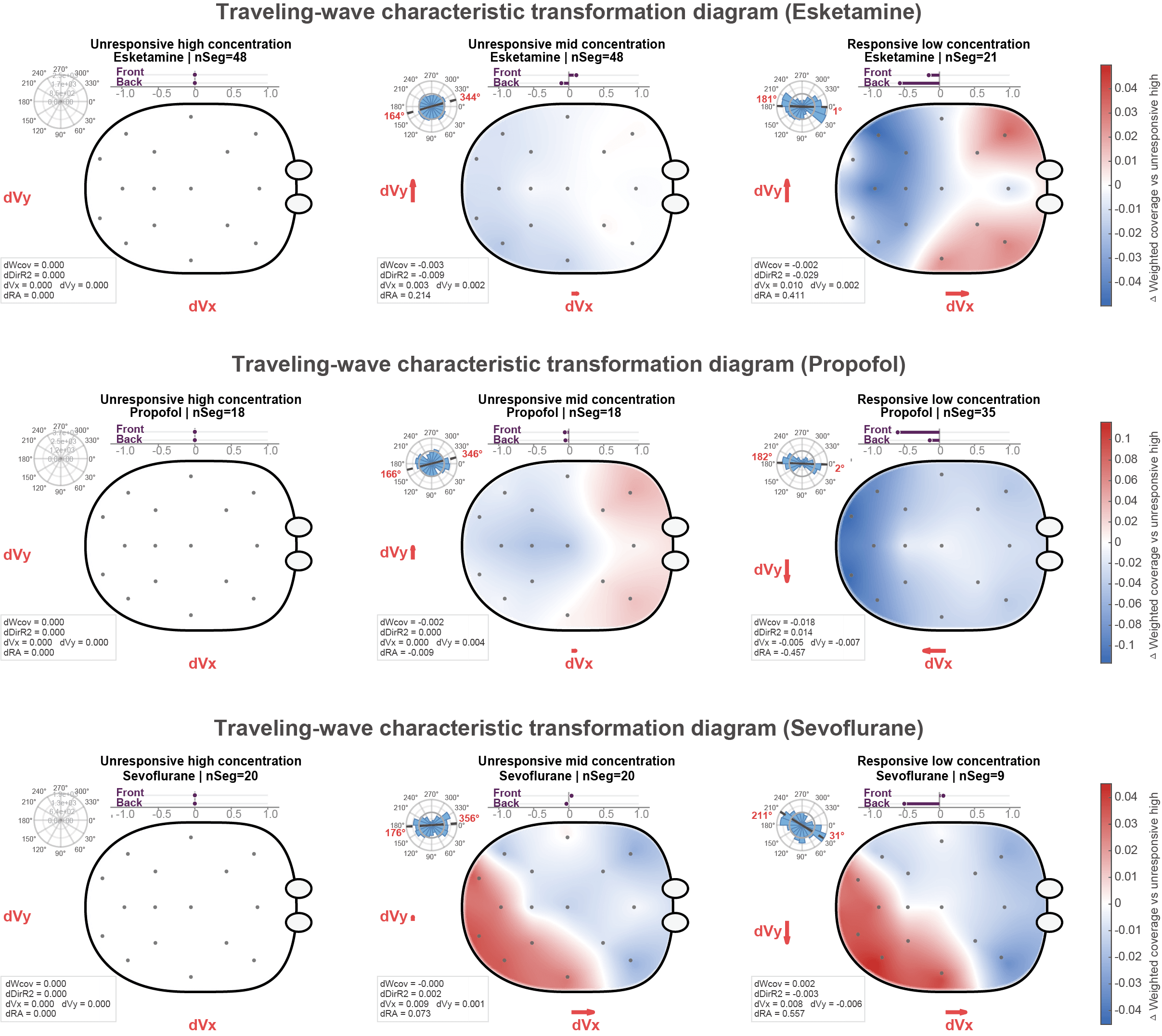

**Figure S3. Baseline-normalized slow-wave travelling-wave transformations across response/concentration groups.**
Same format as Figure S2, except that for each anesthetic condition, the unresponsive high-concentration group was used as the within-condition baseline. The travelling-wave maps, directional summaries, and associated metrics shown here therefore represent baseline-subtracted changes relative to that group.

**Table S2: Traveling-Wave Metrics Summary Table**

**Notation.** $m_{t}\in\{0,1\}$ denotes the valid-wave mask after both reliability masking and strength-threshold gating; $s_{t}$ is wave strength; $\theta_{t}$ is propagation angle; $T$ is the number of analysis frames after edge trimming; $M=\sum_{t=1}^{T} m_{t}$; $W=\sum_{t=1}^{T} m_{t}s_{t}$.

| **Dimension** | **Metric** | **Formula** | **Computation note** | **Physiologic meaning** |
| --- | --- | --- | --- | --- |
| **Propagation extent** | **Coverage** | $\text{Coverage=}\frac{\text{1}}{\text{T}}\sum_{\text{t}\text{=1}}^{\text{T}} \text{ }\text{m}_{\text{t}}\text{=}\frac{\text{M}}{\text{T}}$ | Fraction of analysis frames classified as valid traveling-wave frames. | Higher values indicate that slow-wave activity more often expresses a propagating-wave structure over time. |
|  | **Strength_inMask** | $\text{Strength}_{\text{inMask}}\text{=}\frac{\sum_{\text{t}\text{=1}}^{\text{T}} \text{ }\text{ }\text{m}_{\text{t}}\text{s}_{\text{t}}}{\sum_{\text{t}\text{=1}}^{\text{T}} \text{ }\text{ }\text{m}_{\text{t}}}\text{=}\frac{\text{W}}{\text{M}}$ | Mean wave strength restricted to valid-wave frames. | Reflects how strong and well-formed the wave is once a valid propagating event is present. |
|  | **W-Coverage** | $\text{W-Coverage=}\frac{\text{1}}{\text{T}}\sum_{\text{t}\text{=1}}^{\text{T}} \text{ }\text{m}_{\text{t}}\text{s}_{\text{t}}\text{=Coverage×}\text{Strength}_{\text{inMask}}\text{=}\frac{\text{W}}{\text{T}}$ | Joint index of prevalence and strength across the whole window. | High values mean that valid waves are both frequent and strong; this is the main proxy used in the manuscript. |
| **Propagation order** | **DirR1** | $\text{DirR1=}\left\vert\frac{\sum_{\text{t}\text{=1}}^{\text{T}} \text{ }\text{ }\text{m}_{\text{t}}\text{s}_{\text{t}}\text{e}^{\text{i}\text{θ}_{\text{t}}}}{\sum_{\text{t}\text{=1}}^{\text{T}} \text{ }\text{ }\text{m}_{\text{t}}\text{s}_{\text{t}}} \right\vert\text{=}\frac{\sqrt{\left( \sum_{\text{t}\text{=1}}^{\text{T}} \text{ }\text{ }\text{w}_{\text{t}}\text{cos}\text{θ}_{\text{t}} \right)^{\text{2}}\text{+}\left( \sum_{\text{t}\text{=1}}^{\text{T}} \text{ }\text{ }\text{w}_{\text{t}}\text{sin}\text{θ}_{\text{t}} \right)^{\text{2}}}}{\sum_{\text{t}\text{=1}}^{\text{T}} \text{ }\text{ }\text{w}_{\text{t}}}$ | Strength-weighted directional concentration on the unit circle. | High DirR1 indicates a stable preferred propagation direction within the window. |
|  | **DirR2** | $\text{DirR2=}\left\vert\frac{\sum_{\text{t}\text{=1}}^{\text{T}} \text{ }\text{ }\text{m}_{\text{t}}\text{s}_{\text{t}}\text{e}^{\text{i}\text{2}\text{θ}_{\text{t}}}}{\sum_{\text{t}\text{=1}}^{\text{T}} \text{ }\text{ }\text{m}_{\text{t}}\text{s}_{\text{t}}} \right\vert$ | Strength-weighted axial concentration; theta and theta+pi are treated as the same axis. | Captures whether waves are consistently organized along one principal axis, even when direction can reverse. |
|  | **DirEntropyN** | $\text{DirEntropyN=-}\frac{\text{1}}{\text{ln}\text{K}}\sum_{\text{k}\text{=1}}^{\text{K}} \text{ }\text{p}_{\text{k}}\text{ln}\text{p}_{\text{k}}\text{, }\text{p}_{\text{k}}\text{=}\frac{\sum_{\text{t}\text{∈}\text{B}_{\text{k}}} \text{ }\text{ }\text{m}_{\text{t}}\text{s}_{\text{t}}}{\sum_{\text{t}\text{=1}}^{\text{T}} \text{ }\text{ }\text{m}_{\text{t}}\text{s}_{\text{t}}}$ | Normalized entropy of the direction histogram across K bins. | Higher values indicate more dispersed, less ordered propagation directions. |
| **Propagation pattern** | **Vx** | $\text{V}_{\text{x}}\text{=}\frac{\sum_{\text{t}\text{=1}}^{\text{T}} \text{ }\text{ }\text{m}_{\text{t}}\text{s}_{\text{t}}\text{cos}\text{θ}_{\text{t}}}{\sum_{\text{t}\text{=1}}^{\text{T}} \text{ }\text{ }\text{m}_{\text{t}}\text{s}_{\text{t}}}\text{=}\frac{\sum_{\text{t}\text{=1}}^{\text{T}} \text{ }\text{ }\text{w}_{\text{t}}\text{cos}\text{θ}_{\text{t}}}{\sum_{\text{t}\text{=1}}^{\text{T}} \text{ }\text{ }\text{w}_{\text{t}}}$ | Strength-weighted net bias along the anterior-posterior axis. | Quantifies whether propagation is preferentially biased toward anterior or posterior directions. |
|  | **Vy** | $\text{V}_{\text{y}}\text{=}\frac{\sum_{\text{t}\text{=1}}^{\text{T}} \text{ }\text{ }\text{m}_{\text{t}}\text{s}_{\text{t}}\text{sin}\text{θ}_{\text{t}}}{\sum_{\text{t}\text{=1}}^{\text{T}} \text{ }\text{ }\text{m}_{\text{t}}\text{s}_{\text{t}}}\text{=}\frac{\sum_{\text{t}\text{=1}}^{\text{T}} \text{ }\text{ }\text{w}_{\text{t}}\text{sin}\text{θ}_{\text{t}}}{\sum_{\text{t}\text{=1}}^{\text{T}} \text{ }\text{ }\text{w}_{\text{t}}}$ | Strength-weighted net bias along the left-right axis. | Quantifies lateral propagation asymmetry across hemispheres. |
|  | **RotMag** | $\text{RotMag=}\frac{\text{\vert}\text{R}_{\text{ant}}\text{\vert+\vert}\text{R}_{\text{post}}\text{\vert}}{\text{2}}\text{, }\text{R}_{\text{ant}}\text{=}\sum_{\text{j}\text{=1}}^{\text{N}} \text{ }\text{v}_{\text{j}}\text{⋅}\text{r}_{\text{j}}^{\text{ant}}\text{, }\text{R}_{\text{post}}\text{=}\sum_{\text{j}\text{=1}}^{\text{N}} \text{ }\text{v}_{\text{j}}\text{⋅}\text{r}_{\text{j}}^{\text{post}}$  $\text{v}_{\text{j}}$ represents the local propagation vector at the jth electrode, and $\text{r}_{\text{j}}^{\text{ant}}$ and $\text{r}_{\text{j}}^{\text{post}}$ are the forward and backward rotation templates respectively. | Overall rotational component obtained by projection onto predefined anterior and posterior rotational templates. | Reflects how strongly the local propagation field expresses rotational or vortex-like organization. |
|  | **RA** | $\text{RA=}\frac{\text{R}_{\text{ant}}\text{-}\text{R}_{\text{post}}}{\text{\vert}\text{R}_{\text{ant}}\text{\vert+\vert}\text{R}_{\text{post}}\text{\vert+}\text{ε}}$ | Normalized difference between anterior and posterior rotational components. | Positive and negative values indicate preferential anterior or posterior rotational dominance, respectively. |
